# MAFwright: Processing of MAF genome alignments

**DOI:** 10.64898/2026.12.04.771478

**Authors:** Christopher Klapproth

## Abstract

**Motivation:** The analysis of genome alignments in multiple alignment format (MAF) typically requires many repetitive processing steps, which research groups tend to repeatedly implement in in-house scripts. Besides the redundant effort, errors in the bookkeeping of coordinates and strands easily pass unnoticed, because a wrong coordinate still yields a well-formed file.

**Results:** We present `MAFwright`, a command-line tool and Python library without external dependencies for the processing of MAF genome alignments. It extracts, filters, cuts, merges, deduplicates and converts alignment blocks in streaming pipelines, prepares alignments for comparative RNA structure screens, and builds one alignment per annotated feature. In addition, it checks any MAF file against the genome sequences it was built from and names the likely mistake, so that coordinate errors are found instead of propagated. We analyze the efficiency of the tool in comparison to contemporary alternatives.

**Availability:** `MAFwright` is open source under the MIT license and available from GitHub: https://github.com/EeveelutionaryBiologist/MAFwright.

## Introduction

The Multiple Alignment Format (MAF) is a widely used file format in bioinformatics for representing multiple sequence alignments of nucleic acids or proteins. It is, among others, the standard output format of tools such as the Threaded Blockset Aligner (TBA) [1]. The more modern Cactus progressive aligner [2, 3] generates alignments in the Hierarchical Alignment Format (HAL) [4], which are then typically converted to MAF for further processing [5]. MAF is also the standard format of the UCSC genome browser [6–8]. It facilitates the comparison of homologous sequences across different species or within a single species. The goal is enabling researchers to study conserved regions and evolutionary relationships.

Given how common MAF is, a number of tasks must be carried out very often to prepare alignments for further analysis: extracting the alignment of annotated regions, removing species or low-quality blocks, cutting blocks into windows, or joining fragmented blocks. In many cases, no single tool covers these tasks together, so they are implemented repeatedly, which causes redundancy and endangers reproducibility. Existing tools cover parts of this ground: `MafFilter` [9] provides configurable filter pipelines and population genetic statistics, `mafTools` [10] a collection of programs for comparison, filtering and validation, `wgatools` [11] fast conversion between alignment formats and indexed extraction, and `taffy` [12] indexing and normalisation of alignments in the related TAF format.

A second problem is rarely addressed: MAF coordinate transformations are inherently error-prone. Start positions on the minus strand count from the end of the source sequence, sizes count only bases, and every cut or join of a block must update them for each sequence. A mistake produces a file that is still well-formed and is read without complaint by downstream tools. Format validators cannot detect it, because detecting it requires the genome sequences. This observation in particular forms the motivation for the implementation of `MAFwright`.

`MAFwright` unifies the common tasks behind one command-line interface and adds a check of alignments against their genomes. It was developed for the preparation of genome-wide screens for conserved RNA secondary structure, and provides the steps such screens need.

## Software functionality

`MAFwright` is written in Python (≥3.10) and has no dependencies beyond the standard library. All functions are available from a single command line,

~~~
$ mafwright [program] [options] [file]
~~~

and as a Python library. A typical analysis chains several subprograms in a shell pipeline. Except for `index` (which requires an uncompressed file on disk and writes an .`mfi` index alongside it), every subprogram reads from standard input if the file is given as - and reads gzip-compressed input directly; results go to standard output unless an output file is given with -o (which is gzip-compressed if named `*.gz; describe` writes only to standard output).

Most subprograms process blocks one at a time, so memory use does not grow with the size of the alignment. `Only toFasta` with concatenation and `stitch buffer data` across `blocks` (for the full alignment or the matched regions, respectively). Block scores and the optional i and e lines are kept for blocks that are passed through unchanged and removed whenever a block is cut, subsetted, reverse-complemented or joined, for which they no longer hold. q lines are sliced, reverse-complemented and gap-squeezed along with their sequences and dropped only by `merge`. The first sequence of each block is treated as the reference. Table 1 lists all subprograms.

**Table 1.** Subprograms of MAFwright.

| **Program** | **Description** |
|---|---|
| describe | Summary statistics of a MAF file: number of species and sequences, blocks, columns, average block length and number of sequences per block. |
| blockdescribe | Table of the properties of each block: reference position, length, number of sequences, mean pairwise identity to the reference and gap fraction. |
| select | Extract the parts of blocks that overlap regions in a BED file, optionally with flanks and on the strand of each region. Uses an index if one exists. |
| stitch | Build one alignment per BED region from all blocks that overlap it, in the direction of the region (FASTA). |
| index | Index the reference positions of an uncompressed MAF file for random access by select and stitch. |
| filter | Keep blocks by number of sequences, length, gap fraction and identity to the reference. |
| species | Keep, remove or reorder species; optionally make another species the reference. |
| dedup | Reduce blocks to at most one sequence per species, keeping the copy most similar to the reference, the first copy, or none. |
| thin | Reduce blocks to a limited number of sequences whose pairwise identities are close to a target. |
| window | Cut longer blocks into overlapping windows of fixed length; shorter blocks are kept as-is. |
| merge | Join consecutive blocks whose sequences continue each other. |
| verify | Check every base of an alignment against the genome sequences. |
| toBed, toFasta | Write the reference interval of each block as BED, or the sequences as FASTA, per block or concatenated by species. |

### Regions and features

select extracts the parts of blocks that overlap regions given in a BED file. Insertions relative to the reference stay with the preceding reference base, so that adjacent regions divide a block without losing columns. With an index, only the blocks that overlap a region are read. Since RNA genes are annotated on both strands, select can write each block on the strand of its region. For features that span several blocks, such as unspliced genes or tRNAs, stitch builds one alignment per BED interval (without splicing BED12 exons): the overlapping parts are joined in reference order, reference positions without alignment are filled with N in the reference and gaps in all other species, and features on the minus strand are reverse-complemented.

### Preparing comparative RNA screens

Comparative screens for conserved RNA structure, for example with `RNAz` [13] or `svhip` [14], score short alignment windows, and their models are trained for a limited number of sequences and a certain range of pairwise identities. `RNAz` accepts at most six sequences. The window, thinning and filtering steps that the `RNAz` package provides for this purpose in `rnazWindow.pl` are available as separate subprograms that can be combined freely:

~~~
$ mafwright dedup genome.maf.gz \
     | mafwright window -l 120 -s 40 - \
     | mafwright thin -n 6 -t 0.8 - \
     | mafwright filter -g 0.25 -n 3 -o screen.maf -
~~~

dedup keeps one sequence per species, for example where a species has paralogs. `thin` first removes sequences that are nearly identical to one already kept, then adds sequences to the reference one at a time, each time the one that brings the pairwise identities of the selection closest to the target. `filter` removes blocks by length, number of sequences, gap fraction and identity of each sequence to the reference. Identities are counted over columns in which not both sequences have a gap; columns with an unknown base (`N`) are not counted.

### Merge

Depending on the alignment strategy, genome alignments often contain many very short blocks of only a few columns. Contiguous alignments are broken up, for example, wherever a single sequence is aligned to only part of a block. For analyses of structural conservation, these short blocks are of little use. Since this is hard to control in the alignment program, `merge` joins such blocks afterwards. A sequence of one block is joined to the sequence of the next block that has the same name and strand and starts at most a given number of bases after it (zero by default, joining only contiguous blocks). The references must be joined, and a minimum share of the sequences of both blocks must be joinable; sequences that cannot be joined are removed and counted. Bases between the blocks that were not aligned are written as N and padded with gaps, so that coordinates remain correct. These columns are not an alignment, however. Thus, they are not counted in identities, nor in the gap fraction used by `merge` to remove gappy sequences after merging. Merged blocks are limited to a maximum length.

### Verification against genomes

`verify` reads the genome sequences from uncompressed FASTA files (using .`fai` indices if present), one per species or with full sequence names, and compares every sequence of every block with the genome at its stated position, treating `N` in the alignment as matching any base. Each mismatch is reported with the likely cause: a wrong source size, coordinates outside the sequence range, a wrong strand, a start position counted from the wrong end of the source sequence, a reverse-complemented sequence, a start shifted by up to 10 bases, or other base differences. Malformed lines are reported as well instead of ending the check. `verify` works on MAF files from any program, and exits with a non-zero status if problems are found or if nothing could be checked, allowing it to be used as a check in pipelines.

### Implementation and testing

The test suite compares the output of every subprogram with synthetic genomes: every sequence of every output block must match its genome at its stated position. The suite comprises 689 tests (including five optional parser cross-checks against Biopython [15]). In addition, mutation testing, in which deliberate errors are introduced into the code, was used during development to check that the tests detect errors; the suite detected 173 of 177 hand-written mutants, with the remaining four not changing the behaviour of the program.

## Results & Discussion

As an example, `MAFwright` was applied to the alignment of human chromosome 21 with 29 other mammals from the UCSC genome browser (`multiz30way`, hg38; 526,857 blocks, 11.2 million sequences, 2.1GB uncompressed) [1, 8]. The 92 small non-coding RNA genes on chromosome 21 annotated in GENCODE release 47 [16] were extracted with `select` and aligned per gene with `stitch` (with 50 bp flanks) in less than a second each, using an index that took 64 s to build. The preparation of an RNA screen as shown above, preceded by `merge`, ran as one pipeline in seven minutes, with at most 17MB of memory per process. With default parameters (only immediately adjacent blocks, maximum length of 1,000 columns and at least two sequences), merge reduced the number of blocks from 526,857 to 80,780 and increased the mean block length from 82 to 492 columns, while keeping 98.8% of the aligned reference bases (dropping single-sequence blocks and 1.9 million unjoined sequence entries across merge steps). Before merging, 30% of the aligned human bases lay in blocks shorter than the 120 columns of a window, and after merging 2% (Fig. 1A). Across a 1-in-200 sample of windows (4,550 windows), `thin` reduced the windows from 16.1 to 5.7 sequences on average and moved their all-pairs mean pairwise identity towards the target of 0.8 (median 0.91 before and 0.88 after; Fig. 1B); it remains above the target in most windows, as 27 of the 30 species are primates. After filtering, 865,096 windows with 5.8 sequences on average remained.

**Figure 1.**
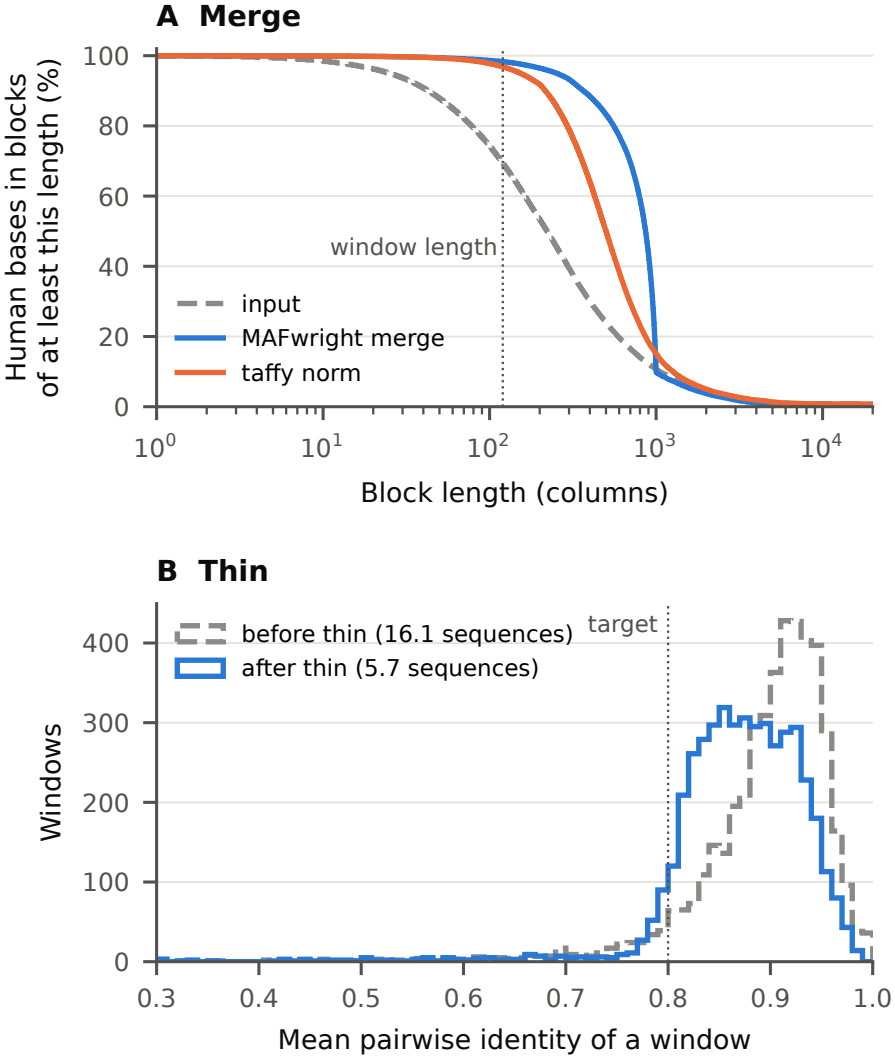
Effect of merge and thin on the chromosome 21 alignment. (A) Share of the aligned human bases in blocks of at least a given length, before merging and after merging with `MAFwright` (default maximum length of 1,000 columns) or taffy. (B) All-pairs mean pairwise identity of the windows (up to 120 columns) of the merged alignment before and after thin (at most six sequences, target identity 0.8); every 200th window (4,550 windows).

`verify` checked the input alignment and every intermediate result against the genomes of human (chromosome 21), chimpanzee (chromosome 21), mouse (chromosomes 10, 16 and 17) and dog (chromosome 31), which hold 1.44 million of the sequences of the input alignment. No errors were found. Each check took between 6 and 60 s.

Table 2 compares run times with `taffy` on the same alignment. `wgatools` could not be included, as it reads only pairwise alignments. `taffy`, written in C, reads the alignment two to three times faster, while `MAFwright` needs less memory to merge blocks and extracts many regions faster, since it reads all regions in one call. The outputs of both tools passed `verify`. Table 3 compares the functions of `MAFwright` with those of related tools.

**Table 2.**
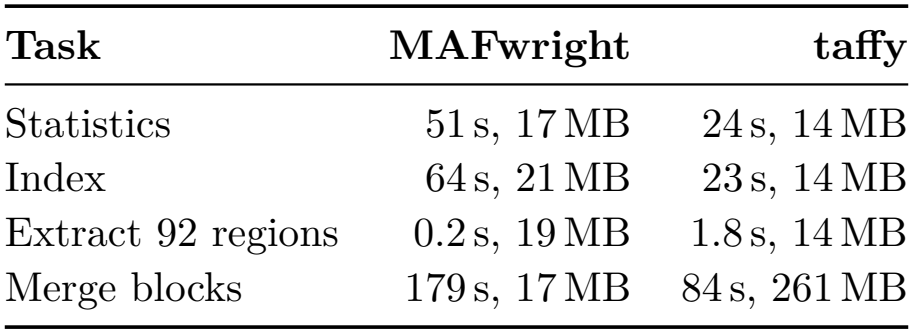
Run time and peak memory on the chromosome 21 alignment (2.1 GB, uncompressed), on a laptop (Intel Core i5-1240P, 16 GB RAM, NVMe SSD); median of three runs. `MAFwright` with Python 3.12, `taffy` 0.0.3 from Bioconda. `taffy` extracts one region per call and merges blocks in TAF, which includes the conversion from MAF.

| **Task** | **MAFwright** | **taffy** |
|---|---|---|
| Statistics | 51 s, 17 MB | 24 s, 14 MB |
| Index | 64 s, 21 MB | 23 s, 14 MB |
| Extract 92 regions | 0.2 s, 19 MB | 1.8 s, 14 MB |
| Merge blocks | 179 s, 17 MB | 84 s, 261 MB |

**Table 3.** Functions of MAFwright and related tools, according to their documentation and, for wgatools and taffy, tests on the alignment used here. –: not available.

|  | **MAFwright** | **MafFilter** | **mafTools** | **wgatools** | **taffy** |
|---|---|---|---|---|---|
| More than two genomes | yes | yes | yes | – | yes |
| Regions from annotation files | BED | GFF/GTF | – | BED | – |
| Index for random access | yes | – | – | yes | yes |
| Compressed input | gzip | gzip, bzip2 | – | gzip, bzip2, xz | bgzip |
| Species selection | yes | yes | yes | – | yes |
| Sliding windows | yes | yes | – | – | – |
| Merging of blocks | yes | yes | – | – | yes |
| Removal of duplicates | yes | yes | yes | – | yes |
| FASTA output | yes | yes | yes | – | – |
| Alignment per feature | yes | – | – | – | – |
| Check against genome sequences | yes | – | – | – | – |

`MafFilter` offers the widest range of filters and statistics, including population genetic and phylogenetic analyses, and `wgatools` and `taffy` are built for speed on very large alignments. `MAFwright` does not compete with them on these points. Its aim is a small, dependency-free tool whose subprograms are easy to combine in pipelines, with the preparation of RNA structure screens and the per-feature alignment of annotated RNAs as main use cases. A dedicated check of results against the genome sequences serves as verification.

## Conclusion

`MAFwright` combines the common processing steps for MAF genome alignments in one tool. It works without external dependencies except a Python installation. As a standalone software, it is well-suited for comparative RNA structure screens, and makes it possible to verify alignments against the genomes they describe.

## Competing interests

No competing interest is declared.

## Author contributions

C.K. conceived and designed the project, wrote all associated software and authored this manuscript. All responsibility for its content as well as the linked GitHub repository lies with him.

## Acknowledgments

The author thanks Sven Findeiß from Leipzig University for his continued feedback and guidance.

## Funding

The projects under which this work was developed were funded by the Federal Ministry of Education and Research of Germany and by the Sächsische Staatsministerium für Wissenschaft, Kultur und Tourismus in the program Center of Excellence for AI-research “Center for Scalable Data Analytics and Artificial Intelligence Dresden/Leipzig”, project identification number: ScaDS.AI.

## Notes

https://github.com/EeveelutionaryBiologist/MAFwright

### Competing Interest Statement

The authors have declared no competing interest.

